# Plasticity across multiple synapses on individual neurons in the visual cortex of mice reared with and without visual experience

**DOI:** 10.64898/2026.12.23.776463

**Authors:** Olivia M. Fitch, Quentin S. Fischer, Michael J. Friedlander

## Abstract

**Introduction:** Conditioning trials with a slight temporal offset of pre- and postsynaptic activation (pairing) can induce long-term potentiation (LTP), long-term depression (LTD), or no change (NC) in synaptic strength in neurons in the sensory neocortex, depending on the timing relationship between pre- and postsynaptic activity. However, such spike timing dependent plasticity (STDP) is not solely dependent on pre- and postsynaptic activation timing—some cells undergo LTP while others undergo LTD in response to otherwise identically timed conditioning. This heterogeneity raises important questions about the nature and dynamics of synaptic plasticity—is the outcome (LTP, LTD or NC) in response to a particular input an intrinsic property of the individual postsynaptic cell, or a local property that varies across synaptic sites on the same cell, and are these properties experience-dependent?

**Methods:** In order to answer these questions, we applied an identically timed synaptic conditioning protocol simultaneously to two separate sets of synaptic inputs onto individual layer 2/3 pyramidal neurons (PNs) in slices of primary visual cortex from mice reared with and without visual experience.

**Results:** In visually inexperienced (binocularly deprived) mice, there was a wide distribution of plasticity outcomes ranging from LTD to LTP, but which favored LTP. Moreover, plasticity outcomes for different sets of synapses onto the same neuron were more likely to be correlated (coupled). However, the same conditioning after visual experience shifted the distribution away from LTP and toward LTD, and plasticity outcomes across different sets of synapses onto individual postsynaptic neurons became uncorrelated (uncoupled).

**Discussion:** These results suggest that there is an innate interaction of plasticity processes across synapses of individual cortical neurons, and that sensory experience subsequently reduces that interaction allowing for increased local control of synaptic plasticity.

## 1 Introduction

Sequential pre- and postsynaptic pairings of activity are effective triggers of synaptic plasticity in sensory neocortex (Frégnac et al., 1994; Markram et al., 1997; Feldman, 2000; Sjöström et al., 2001; Huang et al., 2014) and in hippocampus (Magee and Johnston, 1997; Mehta et al., 1997; Bi and Poo, 1998; Debanne et al., 1998; Song et al., 2000) *in vitro*. Such spike-timing-dependent plasticity (STDP) generally leads to different plasticity polarities—long-term potentiation (LTP) or long-term depression (LTD), depending on whether presynaptic activation leads or follows postsynaptic spiking, respectively (Markram et al., 1997; Bi and Poo, 1998; Sjöström et al., 2001; Frégnac et al., 2010; Vignoud and Robert, 2022). Similar periods of near coincident activation of sensory afferents and postsynaptic neurons induce plasticity *in vivo* (Meliza and Dan, 2006; Jacob et al., 2007; Frégnac et al., 2010; Pawlak et al., 2013; González-Rueda et al., 2018).

Although evidence supports STDP as a key determinant of plasticity polarity in the neocortex, multiple studies have reported heterogeneous plasticity outcomes [from LTP, to no change (NC), to LTD] in response to similarly timed pairings (Sjöström et al., 2001; Ismailov et al., 2004; Hardingham et al., 2007; Sáez and Friedlander, 2009b; Delgado et al., 2010), suggesting that the timing of pre- and postsynaptic activation is not the sole plasticity determinant. Other factors may include: postsynaptic calcium dynamics (Hansel et al., 1997; Yang et al., 1999; Ismailov et al., 2004; Schrader et al., 2004; Inglebert et al., 2020), variability in the conditioning/pairing protocol (Sjöström et al., 2001; Froemke and Dan, 2002; Froemke et al., 2006; Madadi Asl et al., 2018; Buchholz et al., 2023), variation in initial baseline synaptic strength (Volgushev et al., 1997; Hardingham et al., 2007; Sáez and Friedlander, 2009a; Goetz et al., 2021; Buchholz et al., 2023), differences in the spatial-temporal pattern of action potential backpropagation or dendritic location (Spruston et al., 1995; Froemke et al., 2005; Letzkus et al., 2006; Zhou et al., 2015; Landau et al., 2022), species or age differences (Feldman, 2000; Boettiger and Doupe, 2001; Frégnac et al., 2010; Kimura and Itami, 2019; Louth et al., 2021), coactivation of neuromodulatory systems (Bender et al., 2006; Gordon et al., 2006; Huang et al., 2012; Fisher et al., 2017; Louth et al., 2021), or subtle differences in postsynaptic neuronal sub-populations (Ledergerber and Larkum, 2012; Cheng et al., 2022; Xie et al., 2025). However, most of these factors have been accounted for (Abbott and Nelson, 2000; Ismailov et al., 2004; Caporale and Dan, 2008; Holthoff et al., 2010; Graupner and Brunel, 2012).

Alternatively, a difference in initial baseline plasticity state at the time of pairing that is either intrinsically specified during development (Butts and Rokhsar, 2001; Holmgren and Zilberter, 2001; Froemke et al., 2006; Richards et al., 2020; McFarlan et al., 2024) or set by experience (Bienenstock et al., 1982; Kirkwood et al., 1996; Gjorgjieva et al., 2011; Graupner and Brunel, 2012; Chokshi et al., 2021; Dorkenwald et al., 2022) may affect the response. Moreover, the net plasticity behavior of a given neuron in response to such pairings may represent an average response of multiple synaptic inputs onto a cell with some individual synapses undergoing LTP and others undergoing LTD, as suggested by morphological and modeling studies (Weber et al., 2016; Tong et al., 2021; Argunsah and Israely, 2023; Chater et al., 2024; Shafiee et al., 2026).

We surveyed L2/3 pyramidal neurons (PNs) in the primary visual cortex of juvenile mice to answer four questions investigating the source of variability in plasticity behavior. First, in mice reared with normal visual experience, do neurons respond to a fixed timing pre- and postsynaptic pairing protocol with a heterogeneous distribution of plasticity responses as in other mammalian species? Second, do synapses between different sets of afferents onto individual neurons in mice reared with normal visual experience have similar plasticity outcomes? Third, in visually inexperienced mice (reared in the absence of patterned visual experience), is the distribution of plasticity outcomes across neurons different from that in mice reared with normal visual experience? Fourth, is the relationship of plasticity outcomes between synapses made by different afferents onto individual neurons in visually inexperienced mice different from that in mice reared with normal visual experience?

## 2 Materials and Methods

### 2.1 Experimental design

C57BL/6J mice of either sex were reared in standard caging and housed with a 12 h light/12 h dark cycle, an ambient temperature of 22 ± 2°C, at 50 ± 20% humidity. At postnatal day 9-11 (PND 9-11) each litter was divided into three different treatment groups: 1) visually experienced, 2) visually inexperienced, and 3) sham operated. Visually experienced mice were normally reared. Visually inexperienced and sham mice were anesthetized with isoflurane (1-4% in O_2_), given ophthalmic Neosporin (0.025 mg Gramicidin, 1.75 mg Neomycin & 10,000 IU Polymyxin B per ml), and injected with Ketoprofen (2 mg/kg, SC, *q.d.* x 3) once a surgical plane of anesthesia was reached. For visually inexperienced (binocularly deprived) mice, eyelid margins were trimmed and sutured with 6-0 silk, opposing the full extent of the trimmed eyelids. We performed daily inspections to verify eyelids remained sutured and eyes were free of infection until visually inexperienced mice were euthanized for recording. Sham mice received identical treatment to their visually inexperienced littermates (isoflurane, ophthalmic Neosporin, and Ketoprofen) except that their eyes were allowed to open naturally (eyelids were not trimmed, sutured, or inspected).

### 2.2 Brain slice preparation

At PND 25 ± 3 mice of either sex were deeply anesthetized (ketamine 40 mg/kg + xylazine 5 mg/kg, IP) and then decapitated. The brain was removed and placed in chilled cutting solution containing (in mM): 124 NaCl, 2 KCl, 3.5 MgCl_2_, 0.2 CaCl_2_, 1.25 KH_2_PO_4_, 26 NaHCO_3_, and 11 dextrose, and saturated with 95% O_2_/5% CO_2_ to a final pH of 7.4. Acute slices (300 µm) of primary visual cortex were prepared using a Vibratome (Leica 1000P). Slices were maintained for 30 min at 34 ± 1°C in a heated water bath (Isotemp 205, Fisher Scientific) in artificial cerebral spinal fluid (ACSF) containing (in mM): 124 NaCl, 2 KCl, 2 Mg Cl_2_, 2 CaCl_2_, 1.25 KH_2_PO_4_, 26 NaHCO_3_, and 11 dextrose, and saturated with 95% O_2_/5% CO_2_ to a final pH of 7.4. The heat for the water bath was turned off and the slices maintained at room temperature for at least 30 min before being transferred to a 34 ± 1°C submerged recording chamber perfused with ACSF.

### 2.3 Electrophysiological recordings

Slices were visualized using an upright microscope (AxioExaminer D1, Zeiss) equipped with DODT gradient contrast (DGC) and a water immersion lens (Acroplan 40 x 0.75 numerical aperture, Zeiss). Cortical layers were identified based on differential opacity to transmitted light. Two stimulating micropipettes (TST160-6 glass, 1.5 mm outer diameter, 1.02 mm inner diameter; World Precision Instruments) were pulled on a vertical puller (PP-830, Narishige) to an open tip resistance of 6-12 MΩ, filled with ACSF, and attached to a theta glass holder (THS-F15PH, Warner Instruments). The stimulating micropipettes were placed in layer 4 (L4), straddling (medial and lateral to) the target recording site in L2/3, and an individual L2/3 PN was patched (Figure 1A). Recordings were made in whole-cell current clamp mode, and only one cell was recorded in each slice. Recording electrodes were made from glass micropipettes (Corning 7056, 1.5 mm outer diameter, 1.12 mm inner diameter; A-M Systems) pulled on a vertical puller (PP-830, Narishige) to an open tip resistance of 3-6 MΩ. Recording electrodes were filled with pipette solution containing (in mM): 115 K-gluconate, 20 KCl, 10 HEPES, 4 NaCl, 4 Mg-ATP, 0.3 Na-GTP, and 4 phosphocreatine-Na; with pH adjusted to 7.2 (with KOH); osmolarity adjusted to 280–290 mOsm (with mannitol); and Biocytin (0.5%, Sigma-Aldrich) added to allow later histological identification and localization of recorded cells.

**Figure 1.**
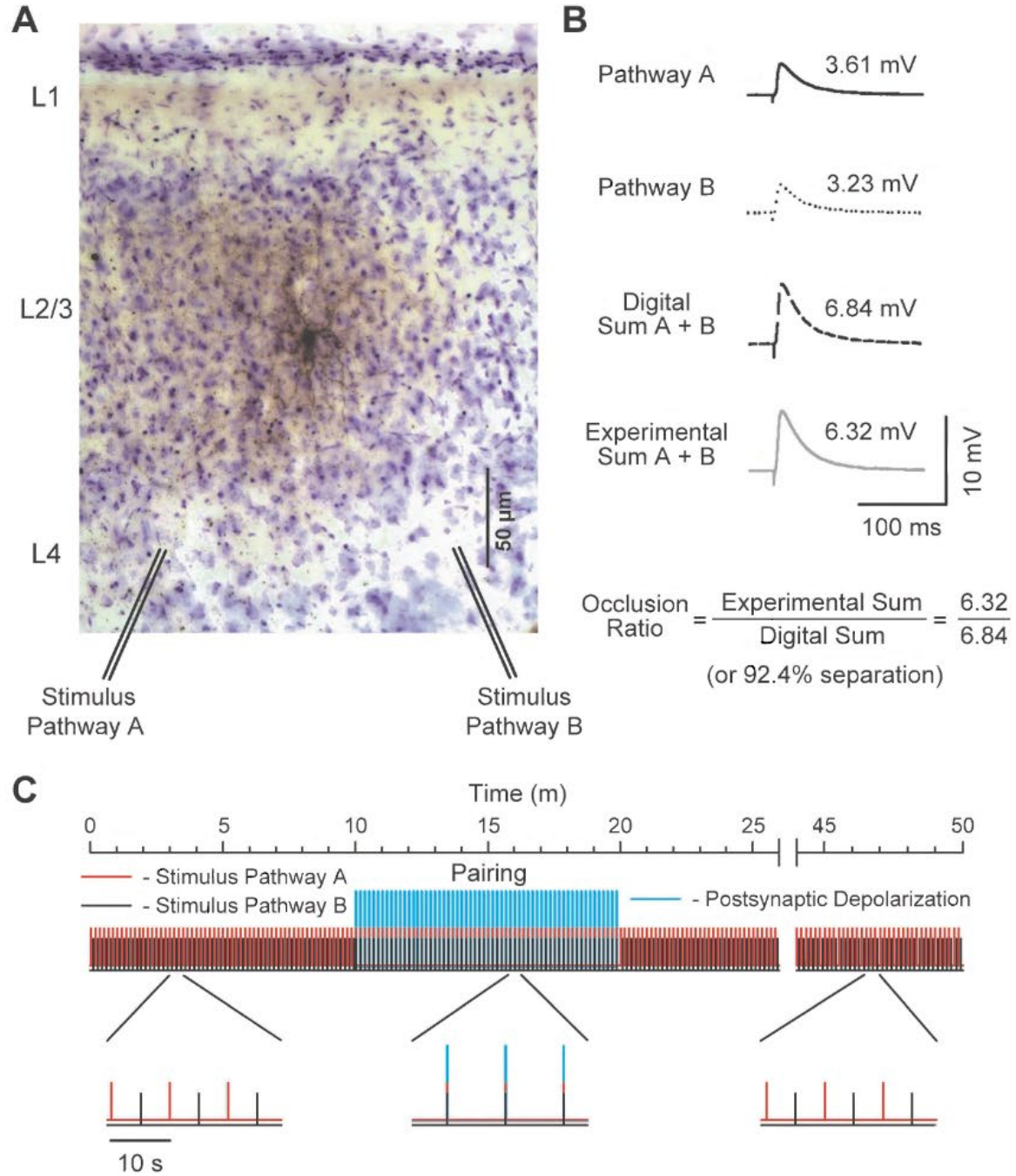
Experimental design. **(A)** Photomicrograph of a visual cortical slice showing: cortical lamination (Nissl stain), a postsynaptic pyramidal neuron (PN) filled with Biocytin (dark brown) recorded in layer 2/3 (L2/3), and position of the two extracellular stimulating micropipettes (for pathways A and B) in layer 4 (L4). **(B)** Occlusion testing examples and calculations. The average postsynaptic response of pathway A (solid line) and pathway B (dotted line) were added to obtain the digital sum (dashed line). The experimental sum (grey line) was the postsynaptic response to activating both pathways simultaneously. The experimental sum is divided by the digital sum to obtain the occlusion ratio, which indicates the percentage separation of the two sets of afferent inputs activated from the different stimulation sites. The example shown has an occlusion ratio or separation of the stimulated afferent populations of 92.4%. Cells were excluded from the dataset if separation was < 80%. **(C)** Schematic timing diagram of pre- and post-conditioning stimulation and conditioning / pairing epochs. Synaptic strength (peak evoked PSP amplitude) was assessed before (pre-) and after (post-) conditioning/pairing by alternating 0.1 Hz afferent stimulation of pathway A (red lines) and pathway B (black lines, stimulus train delayed by 5 seconds relative to pathway A). Conditioning/pairing consisted of sixty simultaneous afferent stimuli delivered to both pathway A and pathway B at 0.1 Hz paired with postsynaptic depolarizations (blue lines, 100 ms in duration, with onset of the postsynaptic depolarizing pulse that evoked several action potentials delivered 10 ms prior to afferent stimulation).

All recordings were made with a Multiclamp 700B amplifier, digitized at 20 kHz with a Digidata 1440A, and analyzed with Clampex 10 software (Axon Instruments, Molecular Devices). Recordings were filtered online at 4 kHz with a four-pole Bessel low pass filter. Cells with membrane potentials more positive than -60 mV and recordings with high access resistance (> 40 MΩ or > 20% the value of the input resistance) were discarded. A 100 ms depolarizing test pulse was injected into the cell. Cells that did not exhibit the regular spiking characteristic of an excitatory cell were identified as putative inhibitory cells and discarded (McCormick et al., 1985). Once recordings stabilized after breakthrough and the formation of a tight seal (> 2 GΩ), membrane potentials were recorded in whole-cell current clamp mode.

Input resistance was monitored before and after conditioning/pairing. Cells in which the input resistance increased by more than 20% were discarded from analysis. The sequential pre-conditioning baseline individual trial postsynaptic potential (PSP) peak amplitude responses were fit to a linear regression. Experiments with an unstable baseline showing a significant trend (drift) in a linear regression fit (*r*^2^ > 0.2; *p* < 0.05) were discarded. Each pathway was stimulated to elicit a PSP with the peak amplitude of approximately 25-33% of the maximal response that could be evoked without inducing spiking during the pre-conditioning baseline period. Peak amplitudes were calculated using Clampfit 10 software (Axon Instruments, Molecular Devices).

After recording was completed, slices were transferred to 4% paraformaldehyde at 4°C overnight. Subsequently, sections were incubated for 24 h in an avidin–biotin–HRP complex at 4°C with 0.1% Triton X-100 (Vector Elite; Vector Laboratories) and developed using diaminobenzidine (Vector Laboratories). Sections were counterstained with cresyl violet and cover slipped with distrene plasticizer xylene (Electron Microscopy Sciences). Finally, sections were examined to verify both PN morphology and L2/3 location of labeled (recorded) cells.

### 2.4 Stimulation

Stimulation of each pathway (A and B) was adjusted to evoke a PSP having approximately 25-33% of the maximum subthreshold response, with the average peak amplitudes for each of the two pathways being as similar as possible (Figure 1B). Additionally, if stimulating the two pathways together evoked an action potential, both stimulation intensities were reduced to ensure a subthreshold combined synaptic response. Once the appropriate stimulation levels were determined, stimulation of pathway A and pathway B was performed in alternating fashion with each pathway being activated separately once every 10 s with a 5 s phase lag between the alternate stimuli for 10 trials for each pathway. Each pathway’s responses were averaged and the digital sum was calculated by adding the averaged individual responses to the stimulation of pathway A to the averaged individual responses to stimulation of pathway B. Subsequently, the experimental sum of the two pathways were determined by simultaneously stimulating both pathways for 10 trials. An occlusion ratio was calculated as the ratio of the experimental sum to the digital sum. The occlusion test was performed to ensure that the synapses activated by stimulation of the two pathways were different (cases were separation was ≤ 80% were discarded). The mean separation of the two pathways for the three treatment groups did not differ (visually experienced = 92 ± 2%, sham = 94 ± 2%, and visually inexperienced = 94 ± 3%; *p* = 0.86, ANOVA).

All experiments used a common stimulation paradigm consisting of: pre-conditioning, conditioning (pairing) and post-conditioning periods (Figure 1C). First, we recorded a 10 min pre-conditioning baseline with evoked PSPs collected in an alternating interleaved fashion at 0.1 Hz separately for pathway A and pathway B. Then ten min of conditioning (pairing) was applied—consisting of 60 pairings at 0.1 Hz of pre- and postsynaptic stimulation over a 10 min period where each simultaneously delivered synaptic stimulus to afferent pathway A and B was paired with a direct depolarizing pulse delivered to the postsynaptic neuron through the patch pipette (100 ms step to -36 ± 5 mV; adjusted to elicit 5 ± 1 action potentials). The postsynaptic depolarizing pulse was initiated 10 ms prior to the combined stimulation of afferents from L4 sites A and B such that the first directly evoked postsynaptic spike occurred 7-9 ms prior to the synaptic stimulation. After conditioning (pairing), a 30 min post-conditioning period consisted of alternating activation of afferent pathways A and B.

### 2.5 Data analysis

Data were analyzed only for those cells for which recordings from both pathway A and pathway B were successful (i.e. had a stable baseline and the full 50 min stimulation paradigm was completed). We obtained successful recordings and evaluated plasticity outcomes from a total of 120 afferent pathways onto 60 neurons from 53 mice including: 42 pathways onto 21 cells from 19 visually experienced mice, 42 pathways onto 21 cells from 18 sham mice, and 36 pathways onto 18 cells from 16 visually inexperienced mice.

Electrophysiological recordings were analyzed using Clampfit 10 software (Axon Instruments, Molecular Devices). For each cell, individual trial evoked PSP peak amplitudes were plotted as a function of time (time plot) separately for each pathway. PSP peak amplitudes were normalized for each cell by taking the average peak amplitude of the individual evoked responses during the last 5 min of the baseline control period (pre-conditioning) and assigning it a value of 1.0. Each individual peak amplitude response was then plotted as a ratio of its amplitude divided by the value of the average baseline response (normalized PSP peak amplitude). Each pathway’s plasticity outcome in response to the pairing/conditioning protocol was characterized: quantitatively as a plasticity ratio, and qualitatively by plasticity category (LTP, LTD or NC) as follows. Plasticity ratio (aka post/pre ratio) was calculated as the average normalized peak amplitude of the evoked PSPs from the last 5 min of post-conditioning divided by average normalized peak amplitude of the evoked PSPs from the last 5 min of pre-conditioning. Plasticity category was determined based on two criteria: 1) at least a 10% change in the post/pre ratio, and 2) a significant statistical difference (*p* < 0.05, paired two-tailed t-test) between the pre and post elements. When both criteria were met, increases were categorized as LTP, and decreases were categorized as LTD. Otherwise, the pathway was categorized as undergoing no change (NC; < 10% change in amplitude, and/or *p* > 0.05). We also generated group time plots calculated as the average of the individual time plots in a group (mean of normalized PSP peak amplitudes ± standard error of the mean for each time point). Plasticity outcomes for group time plots were determined using the same criteria described for individual time plots. Statistical comparisons between the three treatment groups (visually experienced, sham, and visually inexperienced) were accomplished using an ANOVA or Kruskal-Wallis test, with pairwise comparisons as appropriate (SigmaPlot, Graffiti LLC).

We used two methods to determine if the plasticity outcomes for each pathway onto a common post-synaptic cell were correlated (coupled). For the first method, we used a qualitative measure of plasticity outcome (categorization as LTD, NC or LTP). The observed frequencies of LTD, NC, and LTP for all of the individual pathways within a given treatment group, were used to calculate the expected frequency of each possible combination of plasticity outcomes (for the pair of convergent pathways) if associations were random (unrelated): both pathways were LTD (% LTD * % LTD), both pathways were NC (% NC * % NC), both pathways were LTP (% LTP * % LTP), one pathway LTD and one LTP (2 * % LTD * % LTP), one pathway LTD and one NC (2 * % LTD * % NC), and one pathway NC and one LTP (2 * % LTP * % NC). Finally, for each treatment group (visually experienced, sham, or visually inexperienced), the expected versus observed frequency for each possible pair of plasticity outcomes were compared using a chi-squared test (SigmaPlot, Graffiti LLC). In the second method, we used a quantitative measure of plasticity outcome, plasticity ratio, which characterizes both the polarity and magnitude of plasticity. Briefly, for each pair of pathways converging on a common post-synaptic cell, we plotted the plasticity ratio of one pathway against that of the other (pathway A vs. pathway B), and then performed a linear regression analysis to determine the relationship between the plasticity outcomes for all paired pathways in a given treatment group (visually experienced, sham, or visually inexperienced). As a starting point, for a given treatment group, pathway A and pathway B were designated according to the sequence in which they were recorded. The resultant plot was then fitted using a linear regression model and the correlation coefficient (*r*) and the significance of fit (*p* value) to the linear model were calculated.

Additionally, because the designation of pathway A and pathway B was arbitrary we performed a Monte Carlo randomization analysis (using custom code inside of R, version 4.6.0). Briefly, within each treatment group the pathway designations A and B were independently exchanged within each observation with probability of 0.5, after which a linear regression model regressing B on A was applied. This procedure was repeated 10,000 times; and the slope, correlation coefficient (*r*), and corresponding *p* value calculated for each iteration. Finally, the distributions of *r* values were compared across treatment groups using a Kruskal-Wallis test followed by Dunn’s pairwise comparisons (SigmaPlot, Graffiti LLC).

## 3 Results

### 3.1 Plasticity outcomes differ significantly between treatment groups: visually experienced and sham groups show a mean LTD, while the visually inexperienced group shows only a weak mean potentiation

Whole-cell recordings were used to generate time plots of PSP amplitudes evoked by afferent stimulation of each individual pathway onto a common postsynaptic PN. These plots show the peak amplitude of all PSPs evoked by afferent stimulation during the pre- and post-conditioning periods, normalized to the mean PSP peak amplitude of the last 5 min of the pre-conditioning period. Representative examples of individual time plots are provided for each treatment group (Figure 2A-C). Both the visually experienced and sham examples, comparing the last 5 min of pre- vs. post-conditioning, show LTD (characterized by both a significant statistical difference, and a greater than 10% decrease in normalized PSP peak amplitudes). In contrast, the visually inexperienced example shows NC (a significant statistical difference, but a less than 10% potentiation of normalized PSP peak amplitude). We also generated group time plots—aggregates of all of the individual time plots within a treatment group (Figure 2D-F).

**Figure 2.**
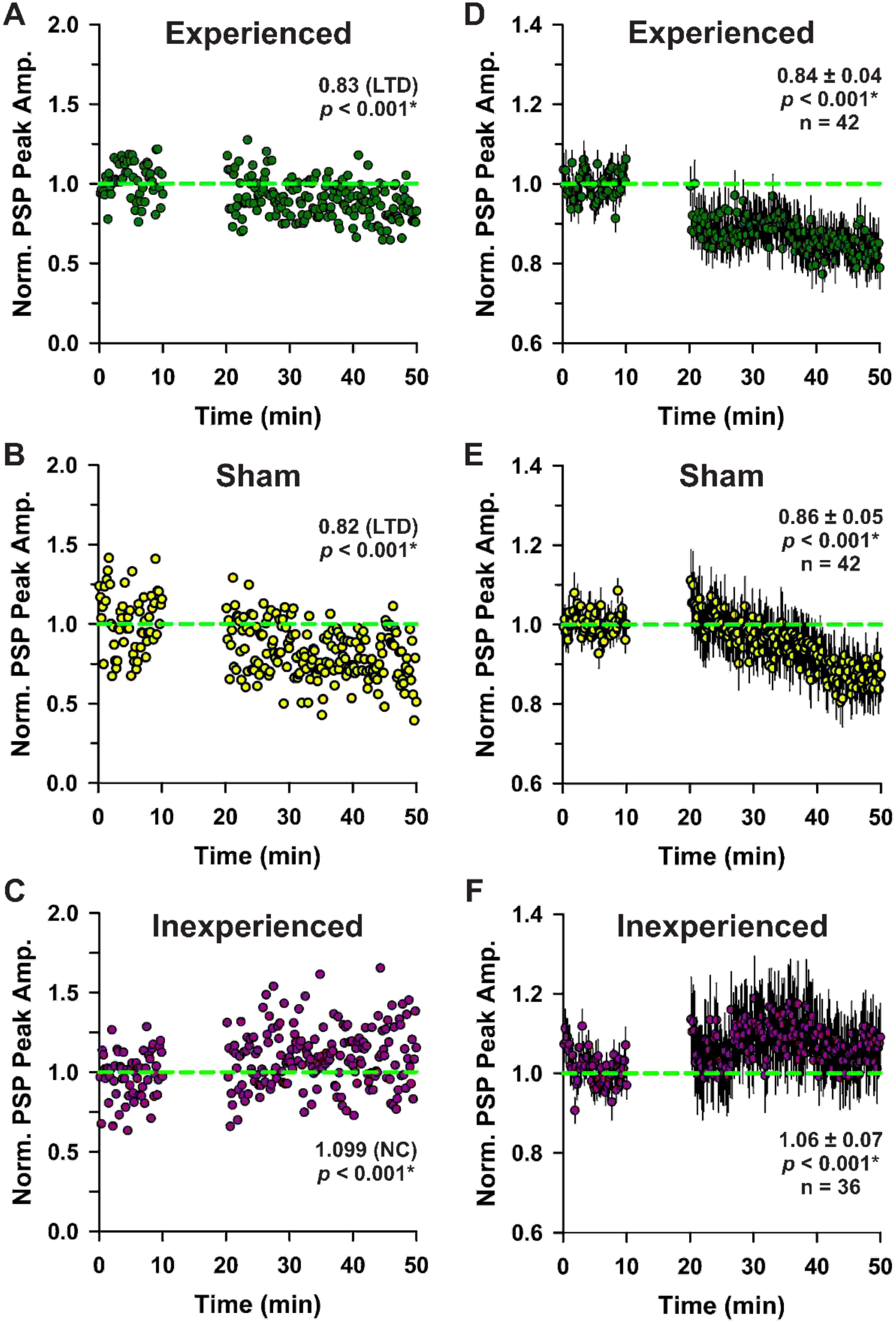
Plasticity is significantly different between treatment groups—with visually experienced and sham groups showing a mean LTD, and the visually inexperienced (binocularly deprived) group showing only a weak mean potentiation. **(A-C)** Representative time plots of the responses evoked by afferent stimulation of one pathway onto a PN recorded from a: A) visually experienced, B) sham, or C) visually inexperienced mouse. Data points represent the peak amplitude of the individual postsynaptic potentials (PSPs) evoked by afferent stimulation during the course of a single experiment [pre-conditioning 0 -10 min, conditioning/pairing 10 -20 min (data not shown), post-conditioning 20 – 50 min], normalized to the average evoked PSP peak amplitude during the last 5 min of the pre-conditioning period (baseline = green dashed line). Inset text indicates the plasticity ratio, and paired *t*-test (comparing the last 5 min of pre- vs. post-conditioning). Note that for the visually experienced and sham pathways these combined measures (> 10% decrease, and significant *p*-value) indicate LTD; while the combined values for the visually inexperienced pathway indicates NC (significant potentiation, but < 10% increase). **(D-F)** Group time plots showing the mean ± standard error of the mean (SEM) for normalized PSP peak amplitudes evoked by afferent stimulation before and after conditioning/pairing for all pathways in the: D) visually experienced group, F) sham group, or F) visually inexperienced group. Inset text shows the average plasticity ratio, and paired t-test—which for the visually experienced and sham groups indicate a mean LTD, but for the visually inexperienced group indicates a mean NC (significant potentiation, but < 10% increase). Comparison of these data reveals a significant difference between treatment groups (*p* = 0.02, ANOVA), and pairwise comparisons (Holm-Sidak) show the visually inexperienced group is significantly different from both the visually experienced group (*p* = 0.03) and sham group (*p* = 0.04), while the visually experienced and sham groups do not differ (*p* = 0.74).

These group time plots, like the individual time plots, show a mean LTD for both the visually experienced and sham groups, and a weak mean potentiation (<10%) for the visually inexperienced group. Statistical analysis of the group data reveals a significant difference between treatment groups (*p* = 0.02, ANOVA), with pairwise comparisons (Holm-Sidak) showing the visually inexperienced group is significantly different from both the visually experienced (*p* = 0.03) and sham groups (*p* = 0.04), while the visually experienced and sham groups do not differ (*p* = 0.74).

### 3.2 Separating pathways by plasticity outcome reveals that the difference in average plasticity between treatment groups, is primarily a consequence of the proportion, not the magnitude, of specific plasticity outcomes

Importantly, within each treatment group plasticity outcomes were heterogeneous: some pathways displayed LTD, some showed NC, and some exhibited LTP. Therefore, to assess whether the change in mean plasticity outcome for each treatment group was a result of the proportion, or the magnitude, of individual pathway plasticity outcomes, or some combination of both, we also generated group time plots aggregated by plasticity outcome (LTP, NC, LTD) within each treatment group (Figure 3A-C). Statistical comparisons between treatment groups revealed no significant difference in the magnitude of LTP (*p* = 0.80, Kruskal-Wallis test), NC (*p* = 0.18, ANOVA), or LTD (*p* = 0.09, ANOVA) outcomes. However, frequency histograms showing the distribution of plasticity outcomes in both visually experienced and sham groups were significantly shifted toward LTD (Figure 3D, E), relative to the visually inexperienced group (that had more pathways showing LTP; *p* < 0.01, *p* < 0.02, respectively; chi-squared tests; Figure 3F), but did not differ from each other (*p* = 0.31, chi-squared test; *cf*. Figures 3D,E).

**Figure 3.**
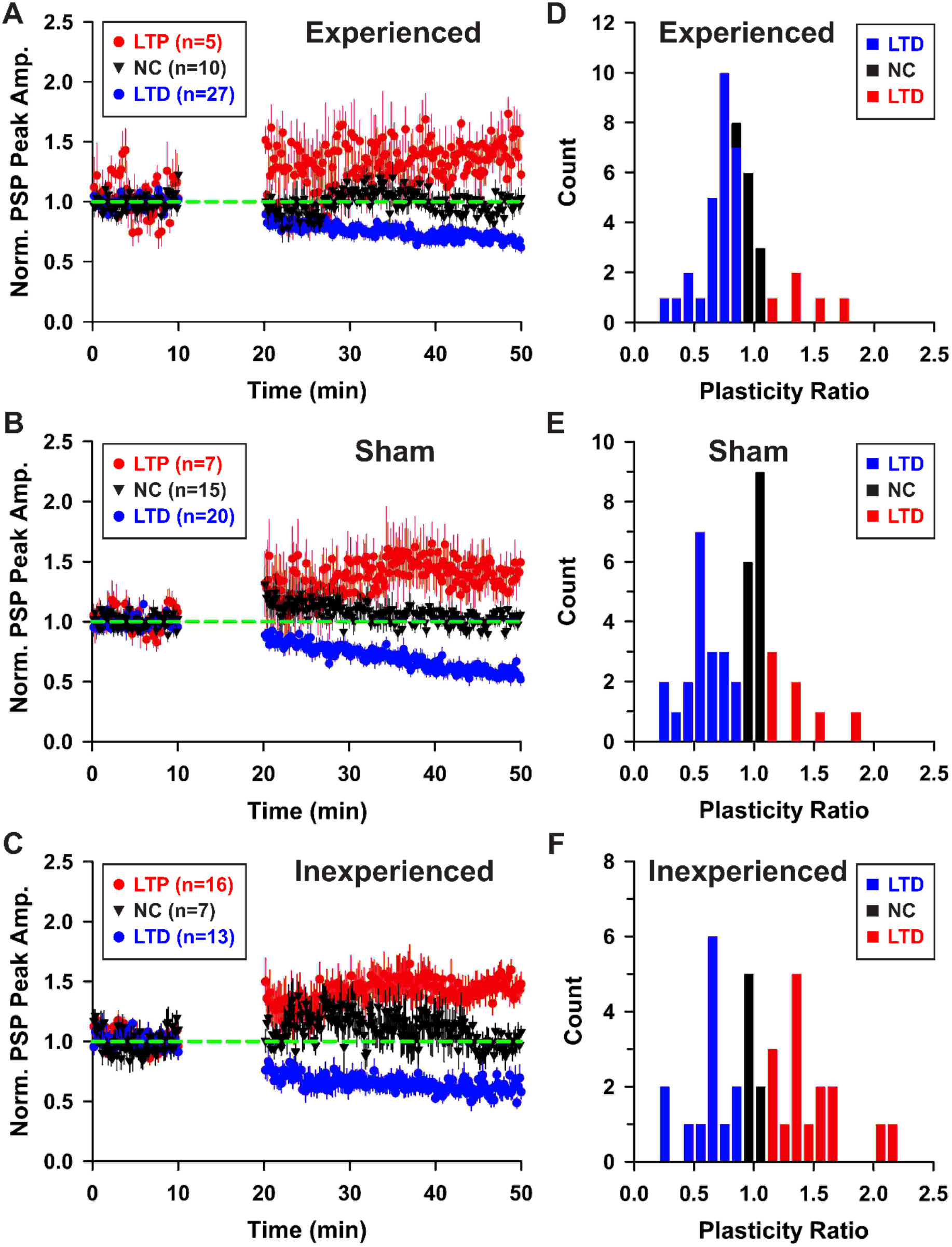
Separating results by plasticity outcome reveals that the difference in mean plasticity between treatment groups is primarily a consequence of the proportion, not the magnitude, of specific plasticity outcomes. **(A-C)** Group time plots segregated by plasticity outcome for the: A) visually experienced group, B) sham group, or C) visually inexperienced group. Data points/bars represent the mean ± SEM. Note, that across treatment groups, there was no significant difference in the magnitude of LTP responses (red; visually experienced = 1.41 ± 0.10, sham = 1.38 ± 0.10, and visually inexperienced = 1.46 ± 0.07; *p* = 0.80, Kruskal-Wallis test), NC responses (black; visually experienced = 0.96 ± 0.02, sham = 1.01 ± 0.02, visually deprived = 0.97 ± 0.02; *p* = 0.18, ANOVA), or LTD responses (blue; visually experienced = 0.68 ± 0.03, sham = 0.57 ± 0.04, visually inexperienced = 0.61 ± 0.05; *p* = 0.09, ANOVA). **(D-F)** Frequency histograms showing the distribution of plasticity outcomes for all pathways in the: D) visually experienced group, E) sham group, or F) visually inexperienced group. Note that the predominant plasticity outcome—for visually experienced and sham groups was LTD (64% and 48%, respectively), but for the visually inexperienced group it was LTP (44%). Moreover, the distributions were significantly shifted toward LTD in both visually experienced and sham groups, relative to the visually inexperienced group (*p* < 0.01 and *p* = 0.02, chi-squared tests), but do not differ from each other (*p* = 0.31, chi-squared test).

Therefore, it is predominantly the proportion (relative number) of individual pathways exhibiting a particular plasticity outcome, and not their magnitude of expression, which determines the mean plasticity outcomes observed for each treatment group.

### 3.3 Afferent pathways converging onto a common postsynaptic PN could have plasticity outcomes that were similar or distinct

In response to simultaneous conditioning, individual pathways converging onto a common postsynaptic PN had either: similar, or distinct plasticity outcomes. Figure 4A shows an example of a cell where convergent pathways showed similar plasticity outcomes—both pathway A and pathway B underwent LTD. Note that the response for both pathways immediately depressed at the conclusion of the conditioning epoch, with one (pathway A) being moderately depressed, while the other (pathway B) was strongly depressed. In contrast, Figure 4B shows an example of a cell where convergent pathways showed distinct plasticity outcomes—with pathway A exhibiting LTP and pathway B displaying LTD. Note that immediately after the termination of the 10 min conditioning period, responses for pathway A were potentiated while those for pathway B were depressed, such that the two sets of responses which had originally been thoroughly co-mingled during the pre-conditioning baseline subsequently became almost completely non-overlapping during post-conditioning.

**Figure 4.**
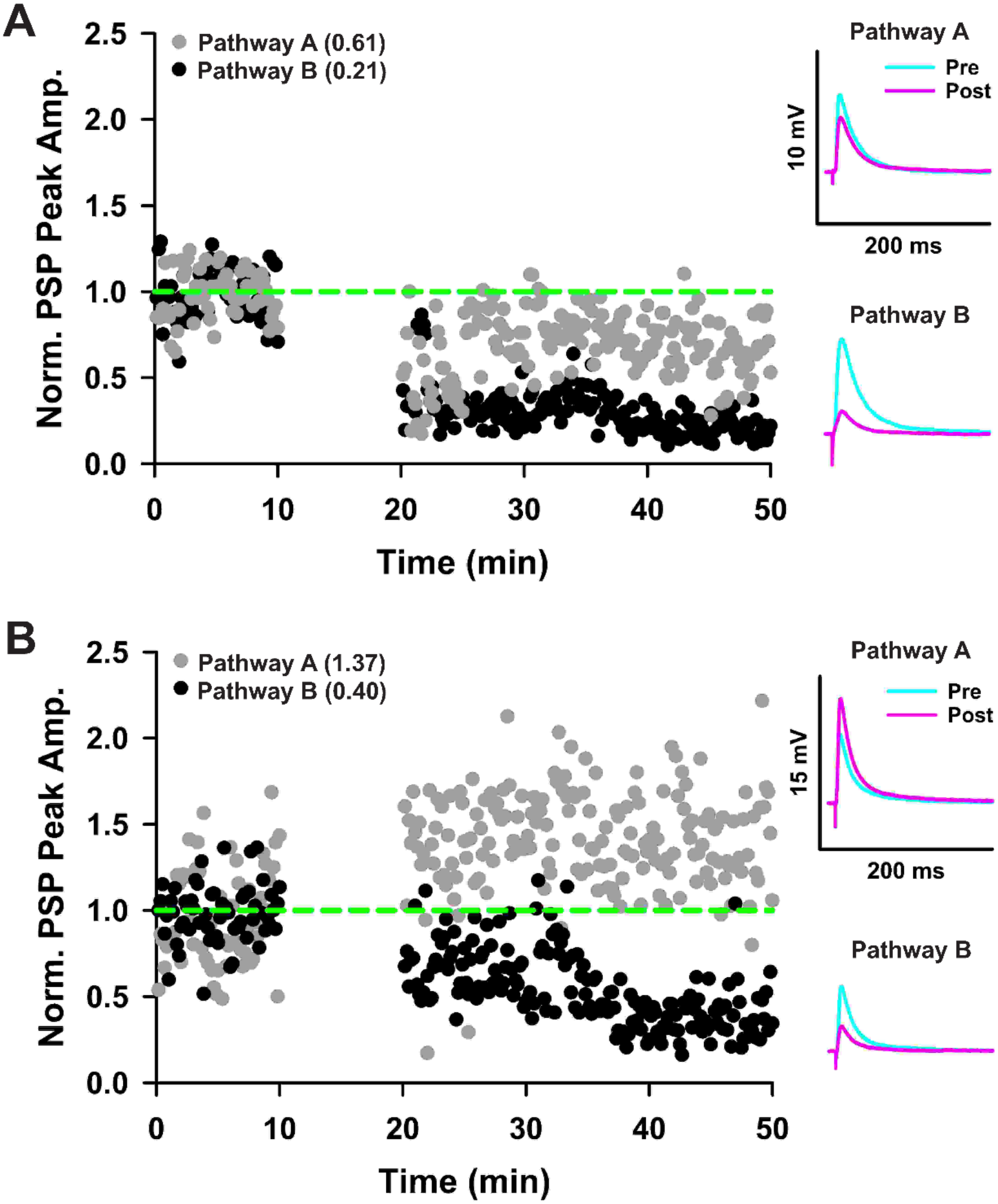
Example plasticity outcomes of separate afferent pathways converging onto a common postsynaptic PN. **(A-B)** Plasticity outcomes of the two pathways converging onto a single PN could be either: A) the same (e.g. both LTD), or B) distinct (e.g. LTP and LTD). Left panels: data points (grey, pathway A; black, pathway B) represent the normalized PSP peak amplitudes evoked by alternating afferent stimulation of the two pathways converging onto a common postsynaptic PN over the course of a single experiment. Baseline = green dashed line. Right panels: insets show the average pre- (aqua) and post- (magenta) conditioning PSPs (summed over the last 5 minutes of the pre- or post-conditioning period, respectively). The examples shown here are from the visually experienced group, but both similar and distinct plasticity outcomes were observed for convergent pathway pairs in all treatment groups (visually experienced, sham, and visually inexperienced).

### 3.4 Testing the independence of plasticity outcomes for convergent pathways onto a common postsynaptic PN using qualitative and quantitative measures

To test whether paired pathways converging on the same postsynaptic cell had independent (uncoupled) plasticity outcomes, we used two methods. First, we used a qualitative method—comparing the observed frequency to the expected frequency of paired pathway plasticity categories to determine if any associations exceeded chance (indicating coupling).

Second, we used a quantitative method—fitting a linear regression model to iterative plots of paired pathway plasticity ratios using a Monte Carlo randomization analysis to assess the degree of correlation (coupling).

Our qualitative analysis (Figure 5), revealed no significant difference between the observed and expected frequencies of paired pathway plasticity categories for any treatment group (visually experienced, *p* = 0.87; sham, *p* = 0.75; visually inexperienced, *p* = 0.43; chi-squared tests) suggesting that either plasticity outcomes in paired pathways were not coupled, or that our qualitative analysis was not sensitive enough to detect an association. The later conclusion is supported by our quantitative analysis of paired pathway plasticity ratios shown in figure 6. Individual examples for each treatment group (Figure 6A-C) show how each plot of paired plasticity ratios was fit with a linear regression model, yielding both a correlation coefficient (*r*) and corresponding significance (*p*) value. Additionally, because the designation of pathway A and pathway B was arbitrary, we performed a Monte Carlo randomization analysis of the data for each treatment group (Figure 6D-F). Notably, for the visually experienced group only 2 of 10,000 iterations produced a significant correlation (mean *r* value = 0.09, mean *p* value = 0.70), and for the sham group only 39 of 10,000 iterations produced a significant correlation (mean *r* value = 0.24, mean *p* value = 0.31), indicating that, for both groups with normal visual experience, the plasticity ratios of the two convergent pathways were independent (uncoupled). In stark contrast, for the visually inexperienced group all 10,000 iterations resulted in significant correlations (mean *r* value = 0.53, mean *p* value = 0.02), indicating that plasticity ratios for the two convergent pathways were correlated (coupled). Moreover, the distribution of *r* values for the visually inexperienced group, was significantly shifted toward higher values (*p* < 0.001, Kruskal-Wallis test) relative to the corresponding distributions for the: visually experienced group (*p* < 0.001, Dunn’s pairwise comparison), or the sham group (*p* < 0.001, Dunn’s pairwise comparison). Together these findings show that visual experience reduces the correlation (coupling) of plasticity outcomes between convergent afferent pathways onto a common postsynaptic PN.

**Figure 5.**
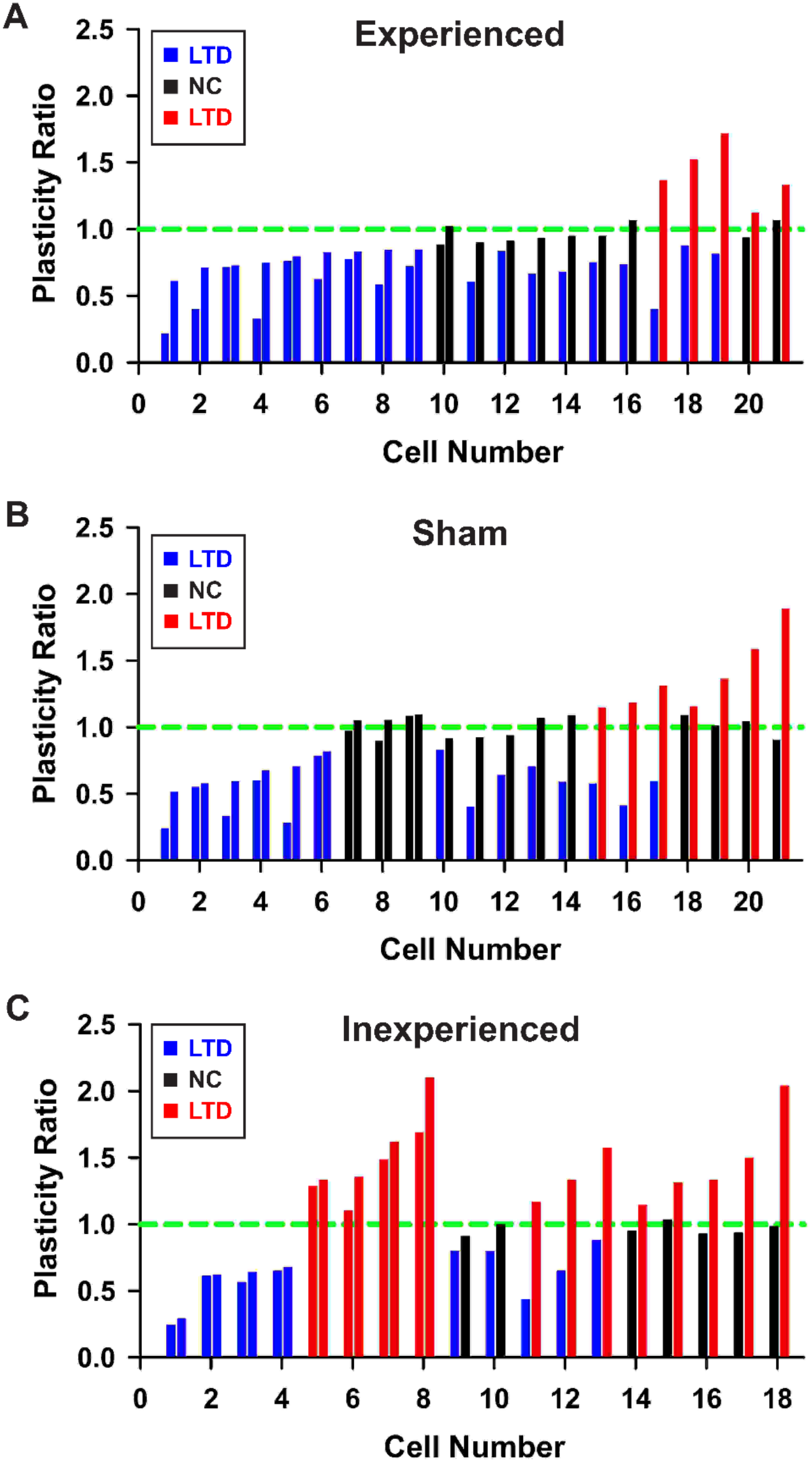
Assessing the relationship of plasticity outcomes for separate afferent pathways converging onto a common postsynaptic PN using a qualitative measure (plasticity categories). **(A)** Plasticity categories of the two pathways converging onto each common postsynaptic cell in the visually experienced group. Results from all 21 cells are plotted. The observed frequency (shown here) was compared with the expected frequency (calculated as described in methods). The frequency of paired pathway plasticity categories (observed vs expected) was: 43% vs 41% LTD-LTD, 5% vs 6% NC-NC, 0% vs 1% LTP-LTP, 29% vs 31% LTD-NC, 14% vs 15% LTD-LTP, and 10% vs 6% NC-LTP. The observed frequencies of paired pathway plasticity categories were not significantly different from that which would be expected if the pathways were paired at random (*p* = 0.87, chi-squared test). **(B)** Plasticity categories of the two pathways converging onto each common postsynaptic cell in the sham group. Results from all 21 cells are plotted. The frequency of paired pathway plasticity categories (observed vs expected) was: 29% vs 23% LTD-LTD, 14% vs 13% NC-NC, 0% vs 3% LTP-LTP, 24% vs 35% LTD-NC, 14% vs 16% LTD-LTP, and 19% vs 12% NC-LTP. The observed frequencies of paired pathway plasticity categories were not significantly different from those which would be expected if pathways were paired at random (*p* = 0.75, chi-squared test). **(C)** Plasticity categories of the two pathways converging onto each common postsynaptic cell in the visually inexperienced group. Results from all 18 cells are plotted. The frequency of paired pathway plasticity categories (observed vs expected) was: 22% vs 13% LTD-LTD, 0% vs 4% NC-NC, 22% vs 19% LTP-LTP, 11% vs 14% LTD-NC, 17% vs 32% LTD-LTP, and 28% vs 17% NC-LTP. The observed frequencies of paired pathway plasticity outcomes were not significantly different from those which would be expected if pathways were paired at random (*p* = 0.43, chi-squared test).

**Figure 6.**
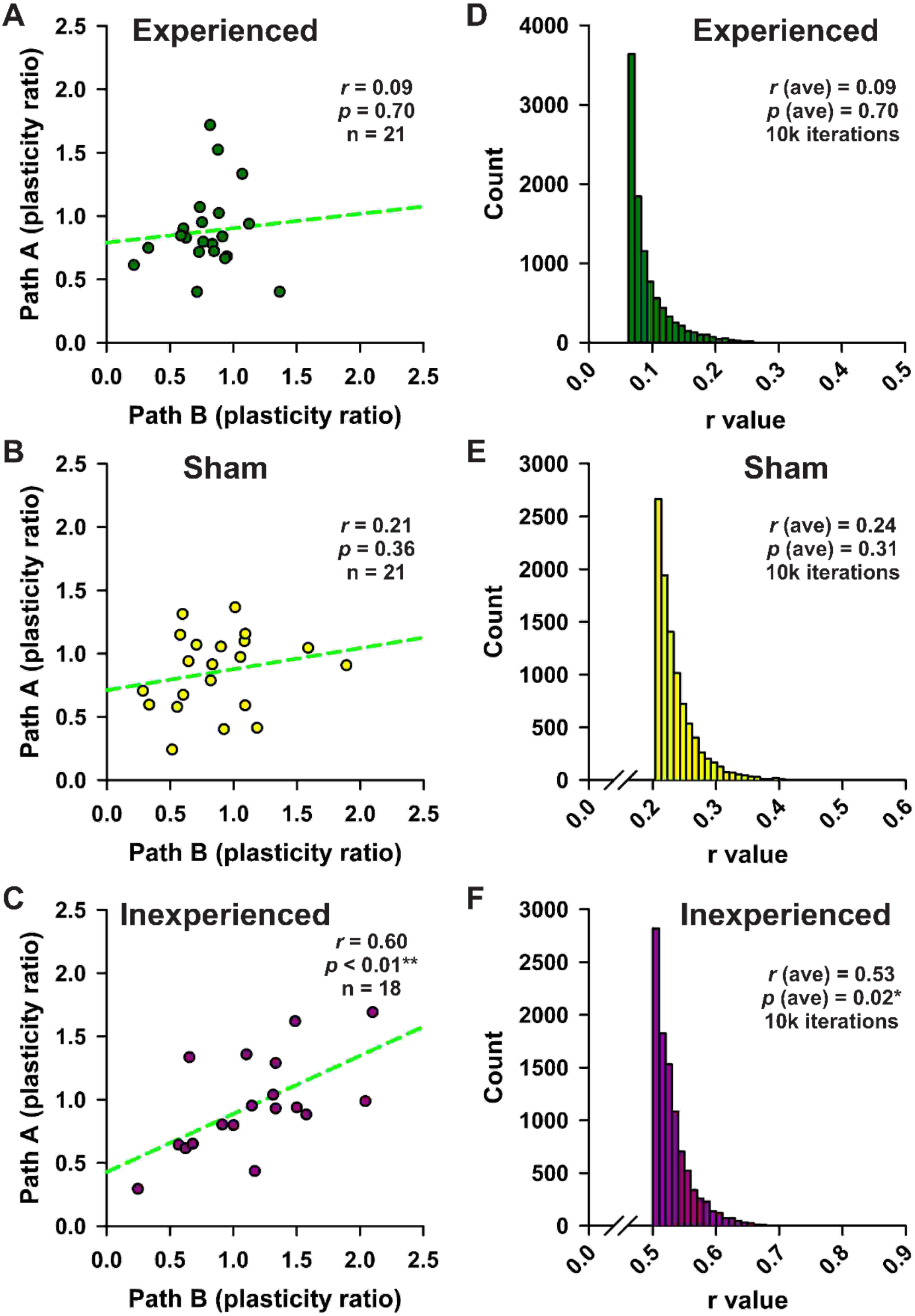
Assessing the relationship of plasticity outcomes for separate afferent pathways converging onto a common postsynaptic PN using a quantitative measure (plasticity ratios). **(A-C)** Scatter plots of the plasticity ratio in pathway A versus pathway B for each common postsynaptic cell in a single example from the: A) visually experienced group, B) sham group, or C) visually inexperienced group. Data are plotted in the order in which they were recorded (with the pathway recorded first arbitrarily designated as pathway A). Each plot was fit with a linear regression model, yielding both a correlation coefficient (*r*) and a corresponding significance value (*p*). Note that no significant correlation is evident between the two convergent pathways, of visually experienced (*p* = 0.70, linear regression) or sham (*p* = 0.36, linear regression) examples, suggesting that plasticity of afferent pathways is independent (uncoupled) in animals with normal visual experience. In contrast, there is a significant correlation (\*\**p* < 0.01, linear regression) between the plasticity ratios of convergent pathways in the visually inexperienced example, suggesting that the plasticity outcomes of afferents are correlated (coupled) when animals are deprived of visual experience. **(D-F)** Because pathway designation as A or B were arbitrary we also ran Monte Carlo randomization analyses. For each treatment group: D) visually experienced, E) sham, or F) visually inexperienced, the designation of pathway A and pathway B was independently exchanged within each observation with a probability of 0.5, after which a linear regression model regressing B on A was applied. This procedure was repeated 10,000 times, producing a distribution of correlation values (*r*) with corresponding significance values (*p*). Notably, for the visually experienced group only 2 of 10,000 iterations produced a significant correlation (mean *r* value = 0.09, mean *p* value = 0.70), and for the sham group only 39 of 10,000 iterations produced a significant correlation (mean *r* value = 0.24, mean *p* value = 0.31), indicating that, for both groups with normal visual experience, the plasticity ratios of the two convergent pathways were independent (uncoupled). In stark contrast, for the visually inexperienced group all 10,000 iterations resulted in significant correlations (mean *r* value = 0.53, mean *p* value = 0.02*), indicating that plasticity for the two convergent pathways are correlated (coupled). Moreover, the distribution of *r* values for the visually inexperienced group, was significantly shifted toward higher values (*p* < 0.001, Kruskal-Wallis test) relative to the corresponding distributions for the: visually experienced group (*p* < 0.001, Dunn’s pairwise comparison), or sham group (*p* < 0.001, Dunn’s pairwise comparison). Together these findings show that visual experience reduces the correlation (coupling) of plasticity in convergent afferent pathways onto a common postsynaptic PN.

## 4 Discussion

### 4.1 Summary

We analyzed plasticity outcomes for two separate synaptic pathways converging onto a common postsynaptic PN in L2/3 from acute slices in primary visual cortex of juvenile mice. As in other species (Sjöström et al., 2001; Ismailov et al., 2004; Huang et al., 2014), neurons from mice reared with normal visual experience (our visually experienced and sham groups) displayed heterogeneous plasticity outcomes (LTP, NC, or LTD) with the population displaying a mean robust LTD (Figures 2D,E; 3A,D and 3B,E) in response to the same conditioning protocol where the initiation of postsynaptic activation preceded presynaptic stimulation. Neurons from animals reared without patterned visual experience (our visually inexperienced group), also exhibited heterogeneous plasticity outcomes, but with a mean weak potentiation across the population due to a more balanced distribution of LTP and LTD (Figures 2F; 3C,F). Importantly, the difference in mean plasticity outcomes between visually experienced and inexperienced groups, was not a result of a difference in the magnitude of individual responses (Figure 3A-C), but rather the proportion of cells displaying LTP or LTD (Figure 3D-F). Additionally, we show that plasticity outcomes for separate pathways converging onto a common postsynaptic PN, are highly correlated (coupled) in visually inexperienced mice (Figures 6C,F), but uncorrelated (uncoupled) in visually experienced mice (Figures 6A,D and 6B,E).

### 4.2 Normal visual experience favors LTD, while binocular deprivation favors LTP

The mean plasticity outcome for all individual pathways recorded in our visually inexperienced group was mean weak potentiation (Figures 2F, 3F, 7A), versus a mean robust LTD in mice reared with normal visual experience—our visually experienced (Figures 2D, 3D, 7B) and sham groups (Figures 2E, 3E). These findings are consistent with previous work showing a lower threshold for potentiation in dark reared mice compared to normally reared controls in response to the same conditioning stimulus (Kirkwood et al., 1996; Guo et al., 2012, 2017) and the role of homeostatic plasticity in rescaling (Goel and Lee, 2007; Rodriguez et al., 2019; Tong et al., 2021; Argunsah and Israely, 2023).

Previous reports have shown that pre- and postsynaptic pairing protocols (like the one we used) can evoke robust NMDA receptor dependent LTP and LTD in L2/3 PNs even before eye opening. From eye opening to adulthood (∼PND 14-60) there is a rapid age dependent decrease in the expression of LTP but not LTD (Yoshimura et al., 2003; De Pasquale et al., 2014), and a concomitant shift in NMDA receptor subunit prevalence from NR2B to NR2A (Quinlan et al., 1999; Yoshimura et al., 2003; Yashiro and Philpot, 2008). This decrease in the NR2B/A ratio reduces: postsynaptic calcium influx, NMDA receptor mediated excitatory postsynaptic current (EPSC) amplitude, and LTP expression (Philpot et al., 2001, 2007; Yoshimura et al., 2003; Yashiro and Philpot, 2008).

Dark rearing from birth significantly reduces the age dependent decrease in both: NR2B/A ratio, and LTP expression (Yoshimura et al., 2003; Philpot et al., 2007; Yashiro and Philpot, 2008). Our data show that binocular deprivation before eye opening (which allows only diffuse non-patterned visual activity) also significantly reduces the age dependent decrease of LTP. Moreover, we demonstrate that this rescue of LTP is not the result of an increased magnitude of individual LTP responses (Figure 3A-C), but a higher proportion of inputs expressing LTP (Figure 3D-F). Importantly, previous work (Ishikawa et al., 2014) shows dark rearing, but not binocular deprivation, prevents the normal increase in EPSC amplitudes during the first two weeks after eye opening—reflecting both: decreased synaptic connectivity, and transmission probability (increased failure rate and fewer EPSCs/effective stimulation event).

Additionally, since dark rearing increases NMDA receptor mediated EPSC amplitudes (Philpot et al., 2007), a substantial decrease in AMPA receptor mediated EPSC amplitudes can be inferred. Together these results indicate that binocular deprivation, but not dark rearing, preserves normal synaptic maturation.

### 4.3 Plasticity outcomes for separate pathways converging on the same PN, are correlated in visually inexperienced mice, but become independent with visual experience

In visually inexperienced mice, plasticity outcomes among different sets of synapses onto the same cell were significantly correlated (coupled; Figure 6C,F). In contrast, for mice reared with normal visual experience (our visually experienced and sham groups) plasticity outcomes of separate pathways converging on the same PN were uncorrelated (uncoupled; Figures 6A,D and 6B,E). Notably, the difference in coupling between treatment groups cannot be attributed to variation in the separation of afferent inputs, since mean separation does not differ between treatment groups (92-94%; *p* = 0.86 ANOVA). The mechanism(s) underlying the correlation of plasticity outcomes for separate pathways could operate at different levels: either globally (Figure 7C) across the entire postsynaptic neuron, or locally at the level of sub-cellular domains (e.g. dendritic branches; Figure 7D).

**Figure 7.**
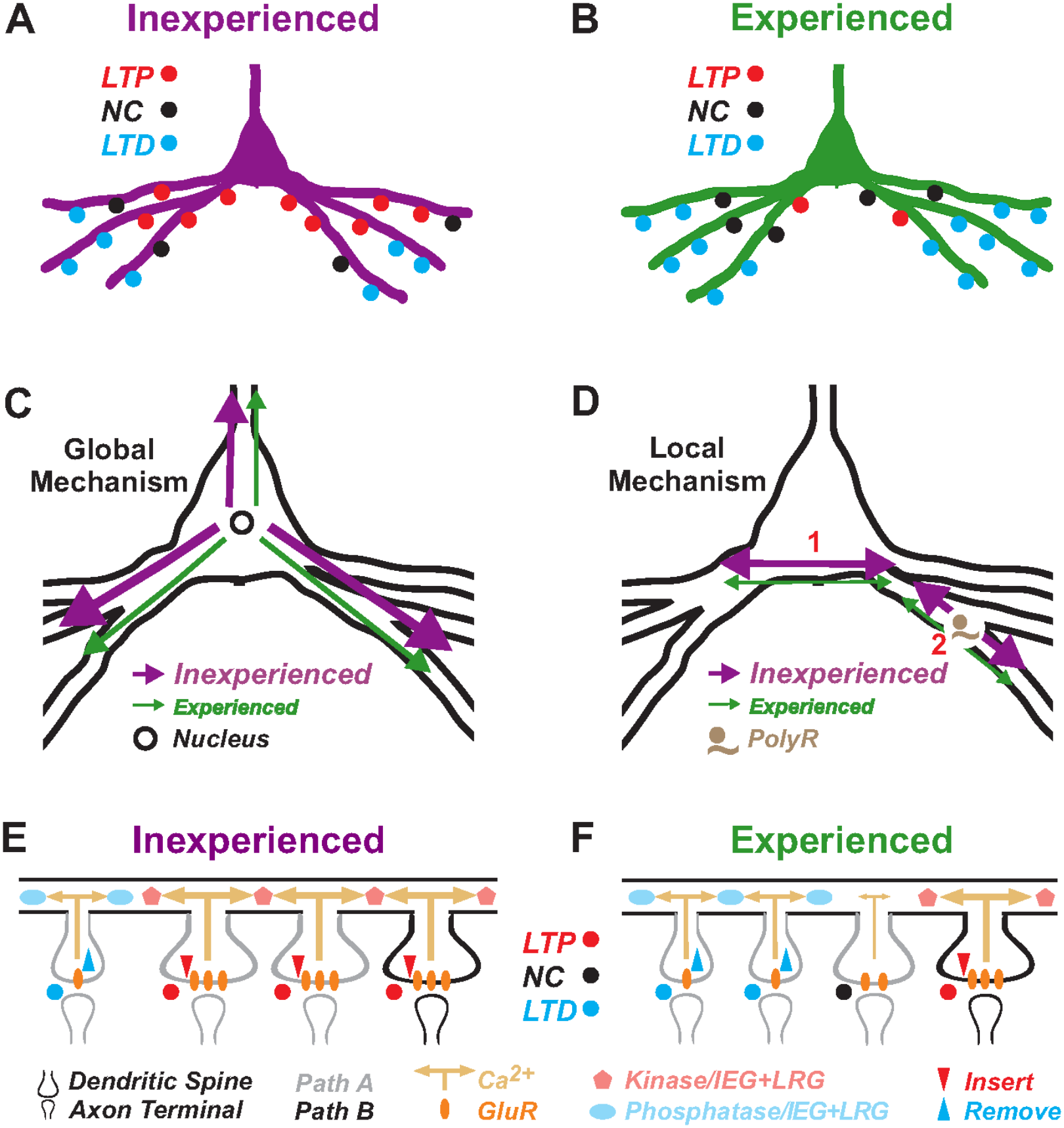
Schematic summary of results and possible mechanisms underlying the differences between visually inexperienced and visually experienced circuit development. **(A-B)** Idealized aggregate representation of a postsynaptic PN representing the: A) visually inexperienced group, or B) visually experienced group, respectively. Our data for the visually inexperienced group PSPs predominantly display LTP (44%, red circles; *cf*. Figure 3F), while the visually experienced group shows PSPs predominantly exhibit LTD (64%, blue circles; *cf*. Figure 3D). **These observations suggest an experience-dependent shift in plasticity from an initial state favoring LTP to a mature state favoring LTD. (C-D)** Our data show the plasticity ratios of convergent pathways onto a common postsynaptic cell are significantly correlated (coupled) in the visually inexperienced group, but not the visually experienced group (*cf*. Figures 6C,F with Figures 6A,D). This suggests some type of coupling mechanism which is degraded or abolished by visual experience—indicated here by arrow thickness (thick purple, visually deprived; thin green, visually experienced). This coupling mechanism may be mediated: C) globally, or D) locally (1 inter-/2 intra-dendritic signal). PolyR = polyribosomes. **(E-F)** Idealized aggregate representation of postsynaptic dendrites/spines (top) with convergent afferent inputs (path A, path B; axon terminals; bottom) in the: E) visually inexperienced, or F) visually experienced group, respectively. Based on previous studies we show a greater number of enlarged dendritic spines with increased expression of glutamate receptors, in the visually inexperienced group. Additionally, we summarize basic cellular mechanisms known to underlie synaptic plasticity. Synaptic plasticity is driven by the activation of glutamate receptors (GluR, orange ovals) leading to influx of calcium (Ca^2+^, gold arrows). Large magnitude brief duration calcium signals activate kinases, transcription and translation (local/nuclear) of immediate early genes/late response genes (IEG/LRGs, respectively; pink pentagons), resulting in increased net postsynaptic glutamate receptor insertion (red arrowheads), spine enlargement, and ultimately LTP (red circles). Moderate magnitude long duration calcium signals activate phosphatases, transcription and translation (local/nuclear) of IEGs/LRGs (respectively, light blue ovals), resulting in glutamate receptor removal (blue arrowheads), spine shrinkage, and ultimately LTD (blue circles).

In visually inexperienced mice, diffuse visual activation might lead to more consistent global levels of phosphorylation and the lack of subcellular redistribution of synaptic markers (e.g. kinases and phosphatases) leading to bidirectional plasticity responses (Lisman, 1989; Coussens and Teyler, 1996; Lee et al., 2000; D’Alcantara et al., 2003; Malenka and Bear, 2004) that would reduce variability in local calcium handling (Hansel et al., 1997; Yang et al., 1999; Nishiyama et al., 2000; Ismailov et al., 2004; Schrader et al., 2004) resulting in more homogeneous plasticity outcomes than in the neurons of visually experienced mice (Figure 7E-F) (Kirkwood et al., 1996; Guo et al., 2012; Li et al., 2017; Francis-Oliveira et al., 2018). Other potential global mechanisms could include: neuromodulation (Edelmann et al., 2017; Foncelle et al., 2018), homeostatic plasticity (Goel and Lee, 2007; Diering et al., 2014; Yee et al., 2017; Rodriguez et al., 2019; Chokshi et al., 2021; Desch et al., 2021), and epigenetic modifications (Cortés-Mendoza et al., 2013; Tognini et al., 2015; Su et al., 2017; Nayak et al., 2022).

In contrast, patterned visual experience could lead to local differences in baseline synaptic strength causing differential metaplastic states (Abraham and Bear, 1996; Gordon et al., 2006; Makino and Malinow, 2011; Yee et al., 2017; Kirchner and Gjorgjieva, 2021) across dendrites of the same cell. In sensory neocortex, the initial strength of unitary synaptic responses are predictive of the final polarity and change in strength of response (Hardingham et al., 2007; Sáez and Friedlander, 2009a; Goetz et al., 2021; Buchholz et al., 2023), suggesting that the previous history and/or initial conditions at a small set of synapses between individual common cells play an outsized role in the future plasticity behavior of those synapses. Different local plasticity states could result from synaptic clustering (Makino and Malinow, 2011; Takahashi et al., 2012; El-Boustani et al., 2018; Tazerart et al., 2020; Kirchner and Gjorgjieva, 2021).

Clustering may be limited by signal spread (Sajikumar et al., 2007; Sosanya et al., 2015; Rangaraju et al., 2017; Magó et al., 2020; Landau et al., 2022; Antic et al., 2026), and / or resource availability (Govindarajan et al., 2011; Chirillo et al., 2019; Rangaraju et al., 2019; Bapat et al., 2024; Chater et al., 2024). Finally, the correlation or independence of plasticity outcomes at distinct sets of synapses within the same cell could also be affected by differential levels of inhibition as visual experience induces the maturation of GABA_A_ receptors (Heinen et al., 2004), and the insertion of gephryn, leading to inhibitory LTP and the clustering of post-synaptic GABA_A_ receptors at synapses (Hensch et al., 1998; Petrini et al., 2014); which— especially when perisomatic—could mediate temporally precise modulation of backpropagating action potentials thereby reducing or suppressing specific heterosynaptic STDP loci (Wilmes et al., 2017).

### 4.4 Conclusions

Our data suggest that before visual experience plasticity responses across separate inputs onto the same neuron are often coupled and favor LTP (conditions optimal for establishing more stable connections). However, patterned visual experience uncouples these individual responses and shifts plasticity to favor LTD. These findings have implications for explaining how experience dependent uncoupling can be permissive for neurons to more easily undergo spatially localized input specific modifications in synaptic strength to accommodate refinements in aspects of visual information processing. Such a mechanism may potentially contribute to the computational diversity of interconnected sets of neurons through dynamic increases in the combinatorial possibilities in which an individual neuron may participate (Manz and Memmesheimer, 2023; Spivak et al., 2024; Yuste et al., 2024; Ding et al., 2025).

## Statements

### Data availability statement

The data that support the findings of this study are included in this original research article. Further inquiries can be directed to the corresponding author.

### Ethics statement

All study procedures were compliant with the guidelines and best practices established by the Institutional Animal Care and Use Committee of Virginia Polytechnic Institute and State University (aka. Virginia Tech), the Association for the Assessment and Accreditation of Laboratory Animal Care (AAALAC) International, and the National Institutes of Health. All study procedures were approved by the Institutional Animal Care and Use Committee of Virginia Tech (protocols: 10-072, 13-055) and followed the National Research Council’s *Guide for the Care and Use of Laboratory Animals*. The study was conducted in accordance with all contemporaneous federal, state, and institutional requirements. Fralin Biomedical Research Institute at VTC (a division of Virginia Polytechnic Institute and State University) is an AAALAC International accredited organization.

### Author contributions

OMF: Conceptualization, Methodology, Software, Data curation, Formal analysis, Investigation, Validation, Visualization, Writing–original draft, Writing–review and editing, Project administration. QSF: Conceptualization, Methodology, Software, Data curation, Formal analysis, Validation, Visualization, Writing–original draft, Writing–review and editing. MJF: Conceptualization, Methodology, Resources, Validation, Visualization, Writing–original draft, Writing–review and editing, Funding acquisition, Project administration, Supervision. All authors contributed to the article and approved the submitted version.

## Acknowledgements

We would like to extend our thanks to: Susanna Kiss for expert technical support, Iskander Ismailov for helpful discussions and commentary regarding the manuscript, and Christopher Grubb of Virginia Tech’s Center for Biostatistics and Health Data Science for performing the Monte Carlo randomization analysis. A preprint of this article is available at biorxiv.org.

## Generative AI statement

The authors declare that generative AI was not used in the creation of this manuscript.

